# Intrinsic dimension estimation in large-scale neural recordings

**DOI:** 10.64898/2026.12.04.771395

**Authors:** Jacopo Fadanni, Marco Salamanca, Irem Topal, Rosalba Pacelli, Alberto Zucchetta, Fabrizio Lombardi, Marco Dal Maschio, Michele Allegra

**Affiliations:** Physics and Astronomy Department, University of Padova, Italy; Biomedical Sciences Department, University of Padova, Italy; Padova Neuroscience Center, University of Padova, Italy; Department of Translation & Language Sciences, Universitat Pompeu Fabra, Spain; Istituto Nazionale di Fisica Nucleare, Sezione di Padova, Italy

## Abstract

The geometry of low-dimensional neural manifolds that arise during simple motor or decision-making tasks has been thoroughly characterized. However, manifolds associated with unconstrained activity or complex tasks have received (relatively) limited attention to date. The analysis of covariance matrix spectra in large-scale recordings suggests that those manifolds can be very high-dimensional, but this result could be contingent on the limitations of linear analysis—low-dimensional, curved manifolds may appear as high-dimensional. Here, we employed an array of intrinsic dimension estimators, including linear and non-linear ones, to systematically investigate the dimension and curvature of large-scale calcium imaging recordings with ∼ 10000 neurons from the mouse and zebrafish brain. Comparing different estimators, we conclude that neural manifolds are high-dimensional, with typical values in the range [50, 350], and approximately flat, both during spontaneous and stimulated activity. Scaling analysis shows that the manifold dimension does not grow unbounded, but saturates when roughly 1000 neurons are included in the analysis. In the presence of temporal subsampling or short recordings, a careful choice of the estimator is needed to correctly characterize the manifold’s dimension. Analyses of synthetic data sets with known properties support these conclusions. Beyond corroborating previous evidence, this work introduces a general (flexible) methodology to confidently assess the dimension of neural manifolds that can be widely applied to investigate large-scale neural recordings.

## Introduction

The increasing availability of dense neuronal recordings (covering from 10^2^ up to 10^5^-10^6^ cells) has encouraged new approaches in the analysis of neural activity [1, 2]. The focus of attention has shifted from single units to population activity, seen as a vector within an abstract “neural activity space” [3]. Within this framework, questions about function, coding, and dynamics translate into questions about the geometry of the *neural activity manifold* (often simply called *neural manifold*), the region of the activity space explored by the system’s trajectory [4–8]. Due to the high dimensionality of the activity space, neural manifolds generally cannot be easily visualized and characterized. Analysis must thus rely on computable and interpretable geometric indicators, among which the neural manifold’s *dimension* stands out. This property has been used to investigate the relationship between circuit structure and population dynamics, in particular the interplay between recurrent connectivity and external noise in shaping the neural manifold [9–21], or to address questions about the neural code — e.g., where and how cognitively relevant information is represented in activity space [17, 22–29]. Moreover, the scaling of the manifold’s dimension with population size or recording length has been used to assess intrinsic limitations and biases imposed by finite sampling on the characterization of collective neural dynamics [30–34].

The majority of works on neural manifolds have focused on experimental settings with a limited number of recorded neurons and relatively simple tasks, where low-dimensional manifolds are consistently observed [22, 35–38]. The geometry of neural manifold arising under complex stimulus spaces and in the presence of large-scale recordings is still comparatively understudied. Previous analyses of large-scale neural recordings have mainly employed linear techniques based on the eigendecomposition of the neuronal activity covariance matrix [10, 11, 14, 18–21, 23, 26, 28, 29, 31, 32, 34, 39–41]. Despite their obvious advantages, such as analytical tractability, these approaches encounter clear limitations in the presence of nonlinear manifolds: (i) low-dimensional, highly nonlinear manifolds may incorrectly appear as high-dimensional [27, 42]; (ii) the number of latent factors controlling behavior may be overestimated [13, 43, 44], and task-relevant and non-relevant directions may be conflated [45, 46]; (iii) if different regions code the same variable with different degrees of nonlinearity, cross-population may reach wrong conclusions [13, 47]; (iv) ignoring nonlinear correlations can lead to overestimating the sample size needed to faithfully reconstruct the neural manifold’s geometry [13].

In light of these concerns, the present work aims to address two main questions. First, *Is there evidence of nonlinear geometry in large-scale neuronal recordings?* Although nonlinear methods are certainly well known in the field, previous work employing them mainly focused on recordings with a relatively limited number of units (≈ 10^2^ − 10^3^), and in settings where the intrinsic dimension of the neural manifold was relatively low [13, 22, 27, 33, 37, 38]. Second, given the sampling limitations that inherently affect neural recordings, *can non-linear analysis provide a more robust characterization of the manifold’s geometry?* When handling large-scale recordings, where the intrinsic dimension is presumably large (≳ 50), finding an explicit non-linear embedding with traditional methods such as Isomap [48], Locally Linear Embedding [49], or advanced techniques based on deep learning [43, 44] is hardly feasible. Nevertheless, as we will show, insights into the linear vs. nonlinear geometry of the manifold can be obtained by comparing linear and nonlinear dimension estimates [37, 38]. Moreover, exploiting nonlinear correlations in the data could soften the sampling requirements to achieve a robust characterization of the manifold, mitigating issues that could arise due to spatial and temporal undersampling, which still affect the vast majority of empirical datasets.

To address these questions, we applied a two-step strategy. First, we assessed the properties of five ID estimators, including linear (PR and PCA) and nonlinear estimators, on a set of manifolds of known properties. In particular, we consider the popular two-nearest-neighbors estimator (Two-NN) [50] and the full-correlation-integral (FCI) estimator [51], which is particularly robust to undersampling and has recently been extended to provide reliable dimension estimation for neural manifolds [52]. We then applied the estimators to several large-scale recordings obtained by calcium imaging in different animal models (mouse and zebrafish).

## Methods

### Datasets

#### Mouse

This dataset is publicly available and comprises the activity of approximately 10,000 neurons in the mouse visual cortex [53]. For detailed methods, we refer the reader to the original study [31].

##### Animals

The original data set included data from 8 mice. Here, we restricted attention to an individual animal for which responses to several stimulus sets were available (mouse ‘M170714_MP032’).

##### Imaging

In each of 4 separate recordings, neural activity was recorded through a two-photon microscope using multi-plane acquisition with planes 30 µm to 35 µm apart; 10 or 12 planes were acquired sequentially, scanning the entire stack repeatedly at 3 or 2.5 Hz. The mouse was free to run on an air-floating ball; a field of view was selected such that ∼ 10,000 neurons could be observed, with clear calcium transients and a retinotopic location. In total, 10,075 ± 1,678 (mean ± s.d.) neurons were obtained over the 4 recordings (from 9,039 to 12,578).

##### Recordings

We analyzed 4 separate recordings. In 2 recordings, stimuli consisted of different normalized images from the ImageNet database [54], with 2,800 different images used in total. The researchers manually selected images that had a mix of low and high spatial frequencies and that did not consist of more than 50% uniform background. All images were uniformly contrast-normalized by subtracting the local mean brightness and dividing by the local mean contrast. The 2,800 natural image stimuli were displayed twice in a recording in two blocks of the same randomized order. All stimuli were presented for 0.5 s with a random interstimulus interval between 0.3 and 1.1 s consisting of a gray screen. In one recording, a smaller set of 32 images from the same set was presented in a randomized order 114 times, with similar presentation parameters. Finally, in one recording, drifting gratings of 32 directions, evenly spaced at 11.25°, were presented 117 times each, lasting 0.5 s each, and with a gray-screen inter-stimulus interval between 0.3 and 1.1 s. The spatial frequency of the stimuli was 0.05 cycles per degree, and their temporal frequency was 2 Hz. In each of the 4 recordings, we also analyzed the activity recorded during the gray screen (spontaneous) periods, whose length ranges from 335 to 4218 samples.

##### Preprocessing

Calcium movie data were processed using the Suite2p toolbox to estimate spike rates of neurons. The underlying neural activity was estimated using nonnegative spike deconvolution. These deconvolved traces were normalized to the mean and SD of their activity during a 30-min period of gray-screen spontaneous activity. For further details, we refer to the original study [31]. Stimulus responses were computed from the first two frames acquired after stimulus onset for each plane. All analyses presented in this study were performed on the preprocessed data available on figshare [53].

#### Zebrafish

This data set comprises neural activity of wild type (WT) zebrafish larvae (four fish) at 6 dpf. We recorded neuronal calcium signals using the nuclear-localized calcium indicator H2B-GCaMP6s. The neural activity was recorded using a two-photon microscope and an electrically tunable lens to acquire a volume of the larval brain.

##### Animals

Tg(elavl3:H2B-GCaMP6s) larvae (6 days after fertilization) were raised at 28 °C under a 12-hour light/12-hour dark cycle, as approved by the Ethical Committee of the University of Padua (61/2020 dal Maschio).

##### Imaging

Fish were embedded in 2% agarose gel and spontaneous brain activity was recorded using a resonant-scanning two-photon microscope equipped with an electrically tunable lens (EL-10-30-C-IR, Optotune). Excitation was set to 920 nm. The field of view was approximately 384 × 768 *µ*m (512 × 1024 pixels). Each volume comprised 15 planes. An axial spacing of 7.5 *µ*m was used for spatial reconstruction. Images were acquired at 30 frames per second, yielding approximately 2 volumes per second. The first plane of each volume was excluded during preprocessing, leaving 14 planes for analysis.

##### Preprocessing

We estimated lateral and vertical shifts between pairs of consecutive volumes, used the estimates to realign the volumes, and averaged over all volumes, obtaining a motion-corrected average volume. Neuronal nuclei were segmented independently in each plane of this average volume using Cellpose [55], fine-tuned on manually annotated images from our recordings. Regions of interest (ROIs) in adjacent planes were linked using spatial overlap and fluorescence-trace correlation. For each resulting ROI, we extracted a raw fluorescence trace by averaging the fluorescence of its voxels at each time point after motion correction. At this step we obtained 12,275 ± 1,765 cells (mean±s.d.). Functional volumes were registered to each fish’s anatomical stack and then to the mapZebrain Atlas using rigid, affine and nonlinear transformations in ANTs (Advanced Normalization Tools). Neurons with missing values (NaNs) in their fluorescence traces were excluded along with their corresponding anatomical data. After removal of NaNs, we obtained roughly 10,000 neurons per fish (11,854 ± 2,000 mean±s.d.), each recorded for 7299 volumes (∼ 1 h). The obtained traces were used for dimensionality analysis without further preprocessing.

### Intrinsic Dimension Estimation

Consider a set *X* = *{***x**_1_*, …,* **x***_P_}* of *P* points embedded in a space with *N* coordinates (i.e., with *ambient dimension N*). In the case of the brain, this typically maps onto *P* activity configurations of *N* neural units. Assuming that the points are contained, exactly or approximately, within a manifold or hypersurface of *intrinsic dimension D < N*, one can try to estimate *D*. There exists a wide array of ID estimation methods (for a classic review, see [56]). To be suitable for characterizing neural activity manifolds, an estimator should provide reliable estimates for non-linear, curved manifolds over a wide range of dimensions, including high dimensions where the manifold is undersampled.

#### Linear methods

Linear ID estimation methods are based on the spectrum of the covariance matrix of the points. Let *λ_k_, k* = 1*, …, N* be the eigenvalues of the covariance matrix in decreasing order (*λ*_1_ ≥ *λ*_2_ ≥ *· · · ≥ λ_N_*). The corresponding eigenvectors are commonly termed *principal components (PCs)* [57]. The ID can be determined by assessing the ‘relevant number’ of PCs. The most common method consists in searching for a linear subspace accounting for a large fraction of the total variance 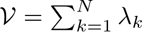, i.e., identifying the minimum *K* such that

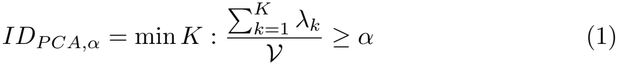

(typical choices are *α* = 0.8, 0.9, 0.95, 0.99). Another method computes the *participation ratio* [58]

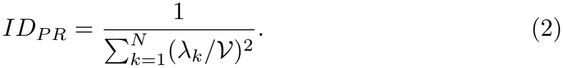

*ID_PR_* corresponds to an ‘effective number’ of relevant dimensions, as typically *ID_PR_ ≃ e^H^*^(***λ***)^, with 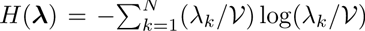 the entropy of the covariance matrix spectrum. Linear methods are appropriate only when the manifold is flat, i.e., it lies on a hyperplane. In the presence of curvature, they can largely overestimate the ID.

#### Non-linear methods

Among non-linear methods, the most commonly used are *fractal* [59, 60] and *nearest-neighbor* methods [50, 61, 62].

##### Correlation dimension

Fractal methods are based on the fact that the number of points found within a spherical volume of radius *r* follows an ID-dependent scaling law. The most common example is the Correlation Dimension (CorrDim) method first proposed in the classic paper by Grassberger and Procaccia [59]. CorrDim focuses on the *correlation integral* (the density of points within a given cutoff distance *r*):

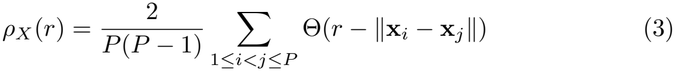

If the points are sampled from a distribution on a *D*-dimensional manifold, then *ρ_X_* (*r*) *∼ r^D^* for *r →* 0. Thus, one can extract the ID by measuring the slope of the linear fit of *ρ* as a function of *r* in a log-log scale (*D* = lim*_r→_*_0_ log *ρ_X_* (*r*)/log *r*). This method can work reasonably well for non-linear manifolds, but is fragile with respect to undersampling, as it requires a number of points scaling exponentially with the ID (“curse of dimensionality”), and thus underestimates high IDs.

##### Full correlation integral

The full correlation integral (FCI) estimator proposed by Erba et al. [51] was shown to be remarkably robust to undersampling, being able to correctly estimate large IDs even in the extreme case *P < D*. The starting point of the method is provided by CorrDim. To address the curse of dimensionality, Erba et al. made the more restrictive assumption that points are sampled from a rotationally-invariant probability distribution on a *D*-dimensional hyperplane. In this case, after normalization of each point to unit norm, the data must lie on a (*D −* 1)-dimensional hypersphere (e.g., a circle for *D* = 2, a spherical surface for *D* = 3), and one can exactly calculate the average correlation integral as a function of *r*:

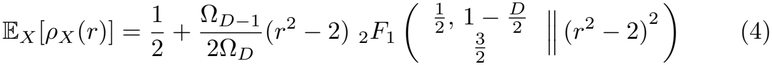

where _2_*F*_1_ is the (2, 1)-hypergeometric function and Ω*_D_* is the solid angle in dimension *D*. To stress that this analytic formula holds away from the small radius limit of CorrDim, the average correlation integral is named *Full Correlation Integral (FCI)*. With this definition, the FCI, as a function of *r*, has a sigmoidal shape with a slope that depends on *D*. Performing a non-linear regression on the empirical density of neighbors (3) using the FCI equation (4) results in an algorithm to determine the ID. FCI, being a global method, suffers in the case of curved manifolds, producing an inflated ID estimate.

##### Local FCI

To overcome this issue, we developed a local version of FCI called lFCI, which considers local neighborhoods instead of the whole dataset [52]. The first step in lFCI is the selection of *M ≫* 1 neighborhood centers and the computation of the ID for neighborhoods of increasing size centered at the selected points. For each neighborhood, we assess a curvature index *δ* as the distance between its barycenter and the closest point of the neighborhood, normalized by the mean nearest-neighbor distance: *δ ≤* 1 means that the barycenter lies on the data (flat neighborhood), *δ ≫* 1 that it lies away from them (curved neighborhood). Local estimates with *δ ≥* 2 or a poor goodness-of-fit (GoF) are discarded; the ID is the peak of the retained estimates and its confidence interval is their 10th–90th percentile range. The underlying rationale is that sufficiently small neighborhoods are approximately flat (*δ ∼* 1), and remain close to the local tangent plane to the manifold, giving correct ID estimates.

In addition to a value for the ID, lFCI provides deeper knowledge about the geometry of the manifold. From the distribution of the IDs as a function of the neighborhood size and the curvature parameter *δ*, contained in the *multiscale ID plot*, it is possible to assess whether the manifold is curved or flat and whether low-variance directions are present. The ID distribution also gives information about the existence of multiple IDs in the manifold. From this distribution, in addition to the ID, lFCI also returns a confidence interval on the estimate.

##### Nearest-neighbors

Nearest-neighbor methods are based on the fact that distances between nearest neighbors obey statistical relations that depend parametrically on the ID. The max-likelihood estimator [61] assumes that the data are distributed on a *D*-dimensional manifold and that the density is uniform in a neighborhood containing the first *K* neighbors of each point. Under this assumption, consider 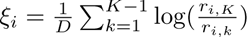 where *r_i,k_* are the distances between point **x***_i_* and its *k*-th neighbors in the data. One can show that

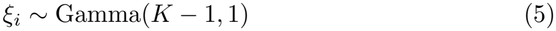

from which one can estimate *D* with a maximum likelihood approach on the empirical *ξ_i_*. The two-nearest-neighbors (Two-NN) estimator [50] restricts the uniform density assumption to the neighborhood containing only the first 2 neighbors of each point. Under this assumption, one can show that

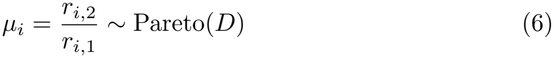

and one can infer *D* through a non-linear fit of the empirical distribution of *µ_i_*. Nearest-neighbor methods also suffer from the curse of dimensionality.

### Random and non-random subsampling of neurons

Dimension estimates typically scale with the number of sampled neurons. To determine the properties of such scaling, one considers samples of increasing size obtained by subsampling the total number of neurons. Here, we applied subsampling with a logarithmic step in base 2. We considered three subsampling procedures: random, spatial, and functional. In the *random* case, neurons were randomly selected; in the *spatial* case, subsampling followed a spatial proximity criterion; in the *functional* case, subsampling followed a functional similarity criterion. To maintain consistent sample sizes across all recordings and sampling procedures, we first subsampled each recording to obtain a sample of size *N ^′^* = 2*^L^*, corresponding to the largest power of 2 smaller than the total number of neurons *N* in the given recording (e.g., a recording with *N* = 9,000 neurons would be subsampled to *N ^′^* = 8192 = 2*^L^* with *L* = 13). To this end, we computed the temporal variance of each neuron’s signal and discarded the *N − N ^′^* neurons with the smallest variance.

In *random* sampling, samples of size 2*^l^* with *l ≤ L* were randomly extracted from the full sample of size *N ^′^* = 2*^L^* with a uniform probability.

In *spatial* sampling, the subsampling took into account the spatial coordinates of each cell (in *µm*) through a procedure that recursively bisected the population along the principal spatial axis of each subsample. Specifically, starting from the original sample of 2*^L^* neurons, we evaluated the spatial dispersion of the constituent neurons. By computing the variance *σ_u_*^2^ along each spatial dimension *u ∈ {x, y, z}*, we first identified the axis of maximum variance, *u^∗^* = argmax*_u_ σ_u_*^2^. Once this principal axis was established, the neurons were sorted along *u^∗^* and split at the spatial median, dividing the parent subsample into two spatially disjoint “clusters” of size 2^L−1^. This bisection process was iterated up to *L* = log_2_ *N ^′^* levels, ensuring that at a given spatial scale *l*, the network was partitioned into *M_l_* = 2*^l^* clusters, each containing a fractional population *f_l_ ≈* 2^−*l*^.

In *functional* sampling, we clustered neurons according to their similarity in activity space (where neighboring neurons have correlated activity). Following a classical procedure, originally developed by Meshulam et al. [63], we used the phenomenological renormalization group (RG) as a method to functionally aggregate neurons. The RG procedure is an iterative method to cluster neurons, passing from *N ^′^* to *N ^′^/*2 neurons. The procedure starts by computing the (pairwise) correlation matrix for all *N ^′^* neurons and sorting all pairs according to their correlation, in decreasing order. Iterating over the sorted pairs (*i, j*), a pair is skipped if *i* or *j* (or both) have already been assigned; otherwise the two neurons are clustered together. The clustering ends after *N ^′^/*2 successful merges, i.e., when all neurons are clustered. These clusters define a new set of *N ^′^/*2 “super-neurons”. For each super-neuron, the signal is the average of the signals of the two corresponding neurons, divided by its time average. Re-computing the correlation matrix for super-neurons and searching for the most correlated pair results in an iterative procedure that, at step *l*, generates *N ^′^/*2*^l^* clusters of size 2*^l^*. The clusters are arranged in a binary tree. While this procedure was originally introduced for coarse-graining purposes (defining coarse-grained super-neurons), here we only use it to identify groups of correlated neurons of increasing size, as in [34].

#### Fitting

The ID scaling with the number of neurons sampled *n* was tested against two scaling models: a power law and an exponential. The power law scaling

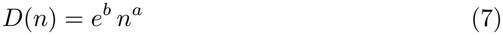

indicates a scale-free system, suggesting that the ID may grow beyond its estimate obtained from the available sample of neurons.

The exponential law

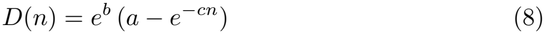

with *a ≈* 1 indicates a bounded scaling, with the ID tending to saturate at a value *e^b^* as the number of neurons sampled reaches the scale given by 1*/c*. The scale 1*/c* of the exponential is the size at which the ID reaches 1 − *e*^−1^ ≈ 64% of its plateau (95% is reached at 3*/c*). To give equal weight to all scales in the fitting, the power law and the exponential law were fitted in a log-log space, where the previous equations become:

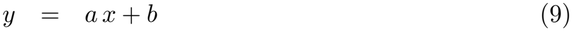

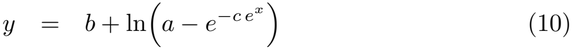

with *y* = ln *D*, *x* = ln *n*. To compare the two models, which have a different number of free parameters, we employed the Bayesian Information Criterion (BIC), defined as

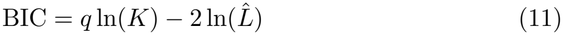

where *q* is the number of free parameters (*q* = 2 for the power law and *q* = 3 for the exponential), *K* is the number of observations, and *L̂* is the maximized likelihood of the model. The BIC penalizes model complexity through the term *q* ln(*K*), discouraging overfitting while rewarding goodness of fit via the log-likelihood term. The log-likelihood was computed as ln 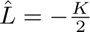 ln(SSR), where 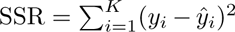 is the sum of squared residuals. This is a simplified form of the Gaussian log-likelihood, obtained by assuming i.i.d. normal errors and analytically optimizing over the variance *σ*^2^, which yields *σ̂*^2^ = SSR*/K*.

### Temporal subsampling

Let *P* denote the total number of samples - each sample corresponding to the activity of the whole population of neurons at a specific time. To understand the effect of *P* (i.e., of the recording length) on the estimated ID, we applied subsampling strategies similar to those used for the number of neurons. In *random* subsampling, we randomly extracted, without repetitions, *m* samples out of the *P* available ones. In *sequential* subsampling, we randomly sampled an initial time point *t* from *{*1*, …, P − m* + 1*}* and considered *m* temporally contiguous samples, starting from the *t*-th sample. By increasing *m*, we thus simulated longer temporal recordings acquired at a fixed sampling frequency. The subsampling was repeated at least 5 times for each of the two strategies to improve the robustness of the estimates. Subsampling at increasing sample sizes allows one to extract a scaling law for the ID and determine the number of samples needed to reliably estimate the ID with the different estimators.

#### Fitting

The scaling of the ID with the number of samples is fitted with an exponential law

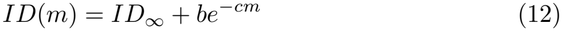

Here *ID_∞_* is the ID given by the estimator in the case of an infinitely long recording. *b* and *c* give information on how fast the estimator reaches the plateau and from which direction, i.e., whether the ID increases or decreases with the number of samples. From the three parameters, it is possible to estimate the minimum number of samples needed to obtain a stable estimate, defined as the number of samples needed to obtain *ID_∞_ ±* 5%, providing useful information for the planning of the experiment, i.e.

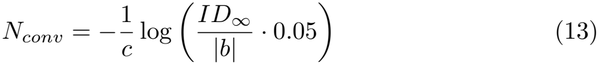

## Results

### Behavior of common ID estimators for manifolds with high linear dimension

Large-scale neural recordings typically exhibit a high linear dimension. In this setting, it is crucial to discriminate between curved manifolds, characterized by a low intrinsic dimension (ID), and flat manifolds whose intrinsic dimension approximately matches the linear one. Distinct ID estimators could behave very differently in these two scenarios, allowing curved manifolds to be discriminated from flat ones. To show this, we generated artificial data considering three alternative scenarios.

#### I: Low-dimensional, curved manifolds

First, we generated an ensemble with 10 repetitions of *N* = 10^3^ data points from low-dimensional, nonlinear manifolds as described by De and Chaudhuri [42]. These manifolds feature a highly non-linear embedding of *D*-dimensional data, where *D* is very low (*D* = 2). The degree of nonlinearity is controlled by the parameter *σ* (*σ* = 1 yields a fully linear embedding, and nonlinearity increases with decreasing *σ*). We estimated the ID using two linear estimators, the number of principal components needed to explain 95% of the variance (PCA-95) and the participation ratio (PR), and three geometric estimators, the two-nearest-neighbors estimator (Two-NN), the full correlation integral estimator (FCI) and its local version (lFCI) (Methods). In Fig. 1A, we show the covariance matrix spectrum as a function of *σ*. The sorted spectrum displays an exponential decay with a characteristic scale that increases with decreasing *σ*. For small *σ*, corresponding to a strong non-linearity, linear methods estimate a very large ID, suggesting a high-dimensional manifold (Fig. 1B): for *σ* = 0.01, PCA-95 reaches ∼1000; albeit smaller, PR estimates are of the same order of magnitude. Non-linear methods behave very differently from one another. FCI, which is known to be unreliable for curved manifolds, behaves similarly to linear methods: estimates are broadly in agreement with those given by PR for low curvature (*σ* ≳ 0.3), while a gross overestimation (10^2^ − 10^4^), or even a complete failure, occurs for high curvature (*σ ≤* 0.1). In contrast, estimators that are robust to curvature effects can correctly spot the low-dimensional geometry of the manifold. Two-NN gives accurate estimates (in the range [2.0, 2.5]) for all values of *σ*. lFCI gives correct estimates for most of the curvature range, failing for *σ <* 0.1 where the estimate becomes unstable. lFCI’s “multiscale ID plot”, showing local ID estimates and curvature index *δ* as a function of neighborhood size *K*, gives insight into the manifold’s geometry: the curvature index *δ* rises to high values (*δ >* 2) for sufficiently large neighborhoods, indicating a high manifold curvature (Fig. 1C).

**Figure 1:**
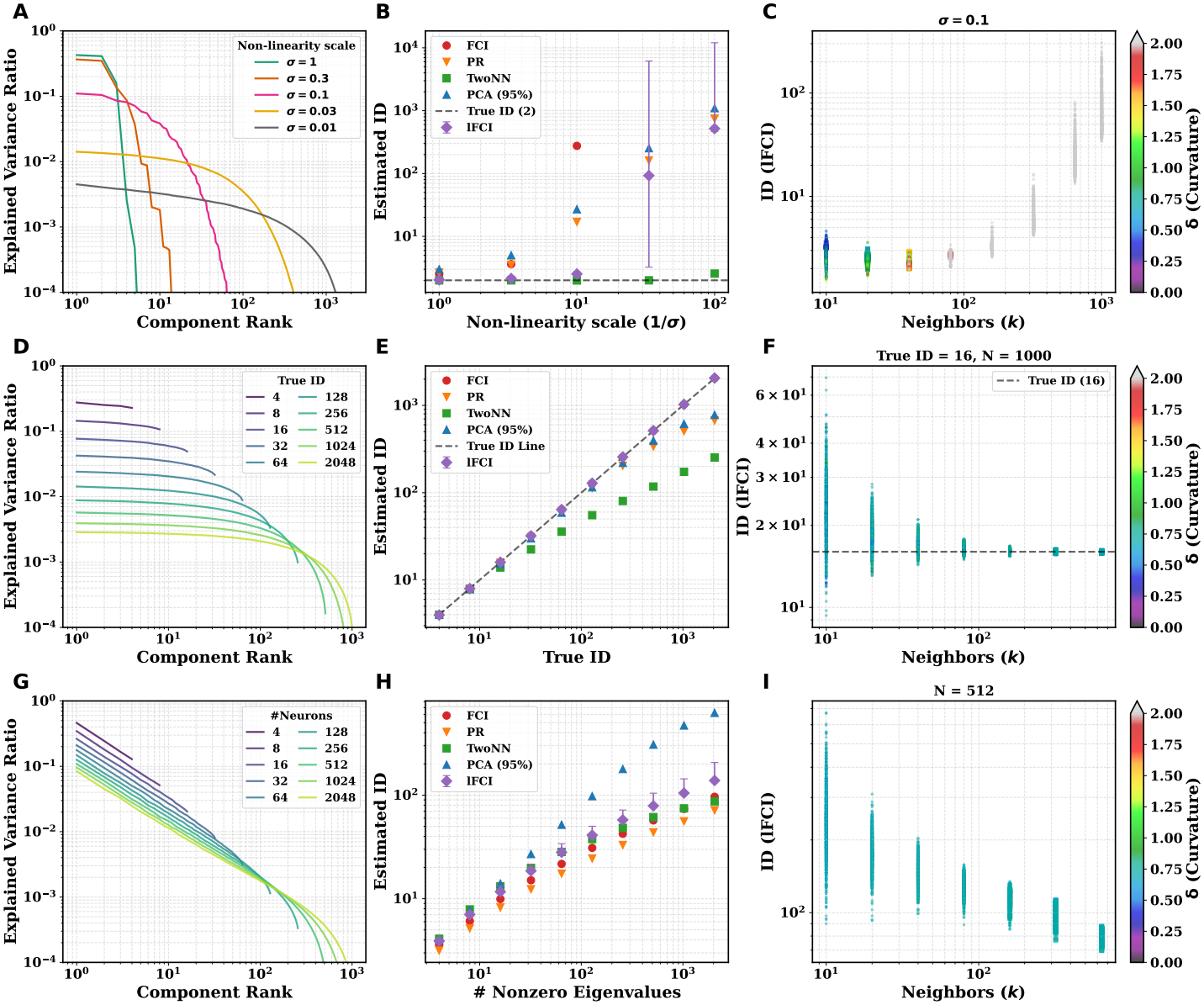
Linear estimators and FCI mistake strong curvature for high dimensionality; Two-NN and lFCI recover the low ID of curved manifolds, and lFCI detects curvature. Results are averages over 10 realizations **(A-C)**. *Scenario I: low-dimensional, non-linearly embedded manifold*. Linear methods (PCA-95 and PR) substantially overestimate the ID, and FCI drastically overestimates it and fails for extreme curvature. Two-NN and lFCI yield correct estimates, with lFCI failing only for extreme curvature, *σ <* 0.1 (B). In lFCI error bars represent the confidence interval 10th–90th percentiles of the local ID estimates retained by lFCI’s GoF and curvature (*δ <* 2) selection, pooled over the 10 realizations. lFCI’s multiscale ID plot (C) shows estimated IDs as a function of the neighborhoods sizes (*K*): at sufficiently large scales, curvature is clearly detected. **(D-F)** *Scenario IIA: isotropic linear manifold*. FCI and lFCI correctly estimate the ID, while Two-NN strongly underestimates it. PCA and PR slightly underestimate it (E). lFCI’s multiscale ID plot (F) detects no curvature. **(G-I)** *Scenario IIB: highly non-isotropic linear manifold*. PR, FCI and Two-NN agree and grow sublinearly with *D*, while PCA-95 approximately tracks the embedding dimension; lFCI’s estimates are larger, but still sublinear (H). The multiscale ID plot (I) detects no curvature and shows that lFCI’s positive bias is due to the method’s sensitivity to local ID estimates from small neighborhoods.

#### IIA: High-dimensional, linear manifolds with flat spectrum

We sampled points from an isotropic Gaussian distribution on a *D*-dimensional plane embedded in *N* = *D* dimensions, with increasing values of *D*. For each *D* we generated an ensemble with 10 repetitions of *P* = 10^3^ data points. The resulting spectrum of the covariance matrix is approximately flat, with a sharp drop after *D* eigenvalues (Fig. 1D). Linear estimators give approximately correct estimates, except for a bias towards underestimation in high *D* (Fig. 1E). The bias can be traced back to undersampling (linear methods generally require a number of points scaling exponentially with the dimension [51]). The behavior of nonlinear estimators is in line with the respective, well-known, strengths and limitations. Two-NN, which cannot cope adequately with high dimensions, drastically underestimates the dimension in high *D* (for *D* = 10^3^, the estimate is ∼ 200). FCI, which is very robust to undersampling when the data distribution fully respects the method’s isotropy assumption [51], gives estimates that perfectly converge to ground truth values. lFCI estimates agree with those given by the global FCI, as expected for linear manifolds. Again, lFCI provides a direct estimate of the manifold’s curvature: the index *δ* remains consistently below 1, indicating a flat manifold (Fig. 1F).

#### IIB: High-dimensional, linear manifolds with power-law spectrum

The isotropy assumption is often dramatically violated in real data, where the variance along different orthogonal directions is often reported to follow a power-law scaling with an exponent close to 1 in mouse cortex [31, 32, 53]. We sampled points from a Gaussian distribution on a *D*-dimensional plane embedded in *N* = *D* dimensions, with variances following a power law with exponent 0.9 (Fig. 1G). For each *D* we generated an ensemble with 10 repetitions of *P* = 10^3^ data points. The behavior of ID estimators in this scenario was not considered by the previous literature, and it is not obvious, as a strong ground truth for the ID is not available. PCA-95, which is highly sensitive to the (fat) tail of the eigenvalue distribution, gives estimates that are essentially comparable to *D* (Fig. 1H). PR estimates grow sublinearly with *D* (reaching ∼ 70 for *D* = 10^3^). FCI and Two-NN show a very good agreement, and follow a similar trend to PR, except that their estimates are higher by a factor of ∼ 1.3. lFCI estimates also follow a similar trend, with estimates larger than those of FCI (up to a factor of ∼ 1.7 for large *D*). This positive bias reflects lFCI’s sensitivity to local ID estimates from small neighborhoods. In fact, local ID estimates display a regular decreasing trend as a function of the neighborhood size, *K* (Fig. 1I). While the global distribution is highly anisotropic, with FCI capturing only the most relevant variation axes, the point distribution of small neighborhoods is much more isotropic, with variance likely to be equally spread among all possible axes. Again, the geometry is correctly recognized as flat (*δ* ≲ 1).

In summary, if a high linear dimension masks a (highly) nonlinearly embedded low-dimensional manifold, Two-NN and lFCI give estimates much lower than the linear methods, and lFCI detects significant curvature (*δ ≫* 1). If data come from a high-dimensional flat manifold, lFCI invariably recognizes the absence of curvature (*δ* ≲ 1). When the variance is uniformly distributed along orthogonal directions on the manifold, the linear methods (PCA-95 and PR), FCI, and lFCI give estimates that are mutually consistent and in agreement with the ground truth, while Two-NN drastically underestimates the dimension. If the variance is distributed highly unequally along different dimensions (e.g., following a power-law scaling), PCA-95 grows quasi-linearly with the embedding dimension *D*; Two-NN, FCI and PR grow sublinearly and broadly align; lFCI also grows sublinearly, but yields larger ID estimates.

### ID estimation in large-scale neural data

Neural recordings from high dimensional stimuli or spontaneous activity show a relatively high intrinsic dimension that partially depends on the dimensionality of the stimulus. In this study, we considered several large-scale calcium imaging recordings, spanning different species and conditions (Methods): (i) recordings from mouse V1 under presentation of various sets of visual stimuli (2,800 natural images; 32 natural images; moving gratings with 32 directions) and during spontaneous activity; (ii) whole-brain recordings of spontaneous activity in zebrafish. All recordings include *N ∼* 10^4^ neurons. The covariance matrix spectrum follows a power-law over two to three decades of ranks, with an exponent 0.7 − 0.9 across all recordings, close to the exponent 1 reported by previous work [28, 31, 34] (Fig. S1). For all data sets, we estimated the ID using linear and non-linear estimators, as in the preceding section.

#### Dimensionality of large-scale recordings is high

In Figure 2 we compare ID estimates from different methods, keeping *ID_FCI_* as a reference. All estimated dimensions are relatively high, irrespective of the estimation method: *ID_PR_ ∈* [40, 300]; *ID_FCI_ ∈* [45, 350]; *ID_TwoNN_ ∈* [30, 300]; *ID_PCA−_*_95_ *∈* [100, 4000]. For visual-stimulation-evoked activity in mouse V1, the dimension is strongly dependent on the complexity of the stimulus space: the highest dimensionality is observed for a large visual stimulus space, 2,800 images (*ID_FCI_ ∼* 250); the lowest, for the simplest stimulus space, 32 gratings (*ID_FCI_ ∼* 45). Spontaneous activity and stimuli of intermediate complexity (32 natural images) yield intermediate dimensions (*ID_FCI_ ∼* 130 and *ID_FCI_ ∈* [50, 200], respectively). For whole-brain spontaneous recordings in zebrafish, we obtain variable IDs, *ID_FCI_ ∈* [150, 350]. We note that recordings come from four different fish, which obviously display inter-individual variability, as already visible at the level of raw activity traces (Fig. S2). Moreover, the recorded volumes differed slightly in anatomical coverage, resulting in uneven sampling of brain regions across fish (Fig. S3).

**Figure 2:**
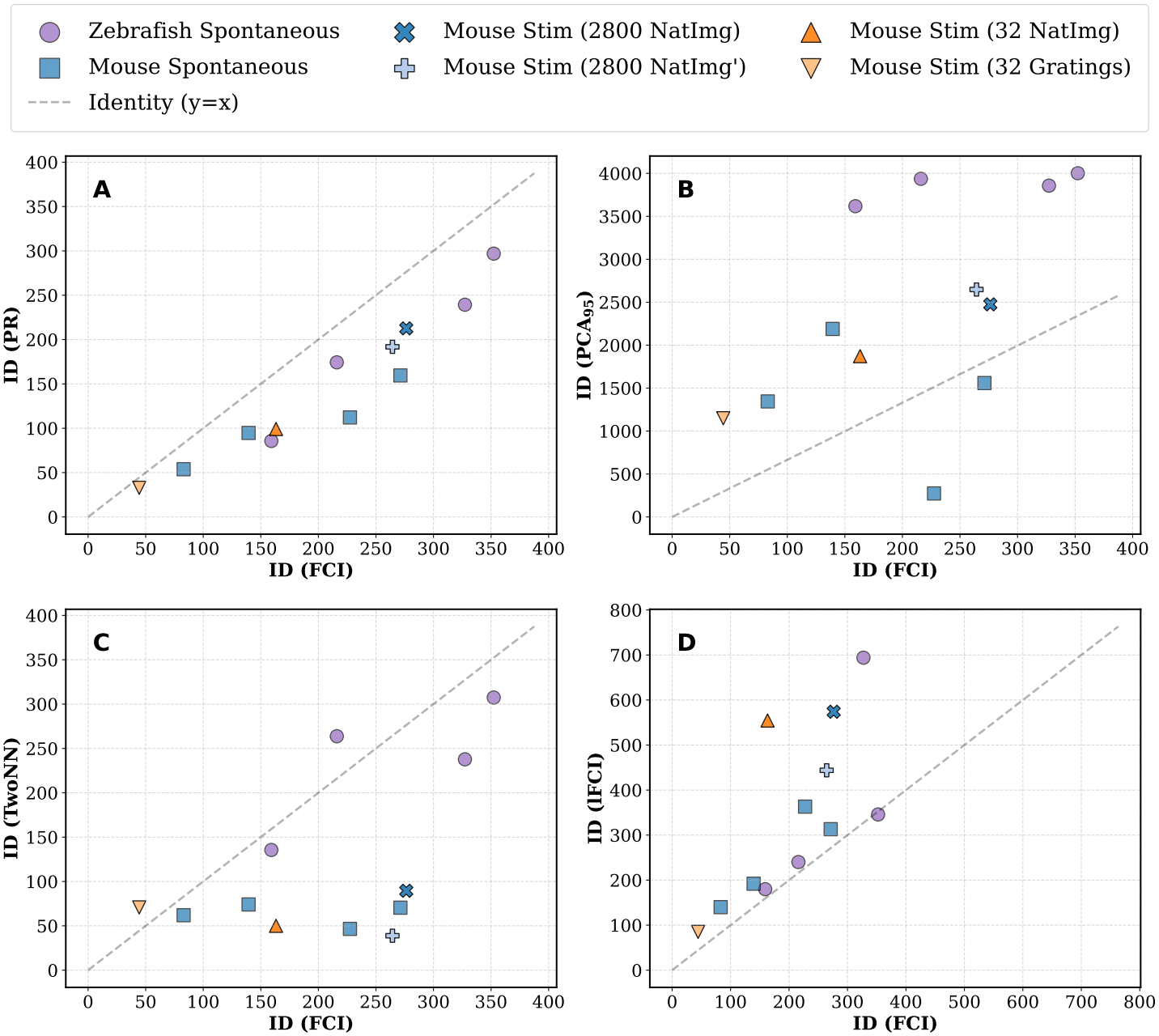
FCI and PR agree on a high ID (∼50–350) across all recordings, PCA-95 overestimates it by up to an order of magnitude, and Two-NN underestimates it in some recordings. Estimated ID for each method versus the FCI estimate. **(A)** PR and FCI consistently estimate similar IDs. **(B)** PCA-95 largely overestimates the dimensionality. **(C)** Two-NN shows mixed behavior, with underestimated IDs in some recordings, due to the curse of dimensionality and to the shape of the sample distribution (Fig. S5). **(D)** lFCI sometimes overestimates the ID relative to FCI, possibly due to local fluctuations that strongly affect small neighborhoods and become less relevant at larger ones.

#### Consistency across the methods

FCI and PR estimate a similar ID (Fig. 2A). PCA-95 gives estimates that are nearly one order of magnitude larger (Fig. 2B). Two-NN mainly estimates an ID similar to the one given by FCI and PR (Fig. 2C), except for some cases where estimates are much lower. The behavior of ID estimators seems to be largely consistent with the scenario IIB analyzed in the previous section, i.e. flat manifold with highly unequal variance along the axes. This picture is strengthened by inspecting the lFCI’s multiscale ID plot (Fig. S4): curvature is always negligible (*δ* ≲ 1), and ID estimates from small neighborhoods are consistently larger than those from larger neighborhoods. Depending on the quality of estimates, the ID histogram is dominated by larger or smaller neighborhoods, leading, respectively, to estimates in line with those of FCI or larger. The only anomaly, with respect to scenario IIB, is the behavior of Two-NN, which is not always consistent with the other estimators. This is probably related to the overall fragility of Two-NN when the distribution of points in a high-dimensional plane is not fully regular, i.e., non-uniform or non-Gaussian (see Fig. S5 and related discussion).

In summary, large-scale neural activity lies on high-dimensional, approximately flat manifolds with a power-law eigenvalue structure and an effective dimensionality that is consistently captured both by linear (PR) and non-linear (FCI) estimators.

### ID scaling with the number of recorded neurons

By analyzing large-scale recordings comprising *N ∼* 10^4^ neurons, we showed that combining different estimators can yield a consistent picture of the manifold’s geometry and ID. Here, we ask whether the same conclusions could be reached using recordings with a substantially lower number of units. To this end, we systematically sub-sampled the available recordings, and analyzed how ID estimates scale as a function of the number of sampled neurons (see methods for details). In principle, the scaling could be affected by the specific method chosen to subsample neurons. Following [34], we repeated the analysis using three sampling strategies (Methods): (i) *random sampling*, which randomly selects a given fraction of neurons; (ii) *spatial sampling*, which corresponds to choosing a fraction *f* of units that are close in Euclidean distance. (iii) *functional sampling*, which consists in selecting a fraction *f* of maximally correlated units, as identified by a functional renormalization group approach; in Figure 3A, we show an example of scaling for FCI and random sampling of neurons from an individual recording of spontaneous activity in zebrafish. *ID_FCI_* essentially saturates at a fraction *f* = 0.1, corresponding to ∼10^3^ neurons. To capture the scaling trend, we fitted both a power law and an exponential, using the Bayesian Information Criterion (BIC) to select the preferred model. Due to the saturation, the exponential model provided a much better fit (*BIC_exp_*= −22.2*, BIC_pl_* = 5.4). We repeated the analysis for all recordings and all ID estimation methods. In Fig. 3B we compare the BIC values for the exponential and the power-law model. The exponential model was preferred to the power-law one for all estimators, except Two-NN. The non-saturating behavior of *ID_Two−NN_* probably reflects the fact that this estimator is fragile to undersampling. Two-NN estimates are systematically lower than those of other methods, and the analysis indicates that the gap progressively reduces as the number of analyzed neurons grows (Fig. S6; all estimators saturate but Two-NN, for which the power-law is preferred): thus, we can reasonably conclude that if a larger number of neurons were available, e.g. 10^5^ or 10^6^, Two-NN would eventually stop growing and saturate at a value consistent with estimates provided by the other methods. *ID_FCI_* and *ID_PR_* generally reached a plateau for *f ∼* 0.1 (Fig. S7). This finding suggests that the ID would not grow substantially if the number of recorded neurons was increased further, and *N ∼* 10^3^ neurons are sufficient to correctly characterize the ID of the manifold. *ID_PCA−_*_95_ reached a plateau much later, for *f ∼*1, reflecting the oversensitivity of this method to extremely small eigenvalues in the tail of the distribution.

**Figure 3:**
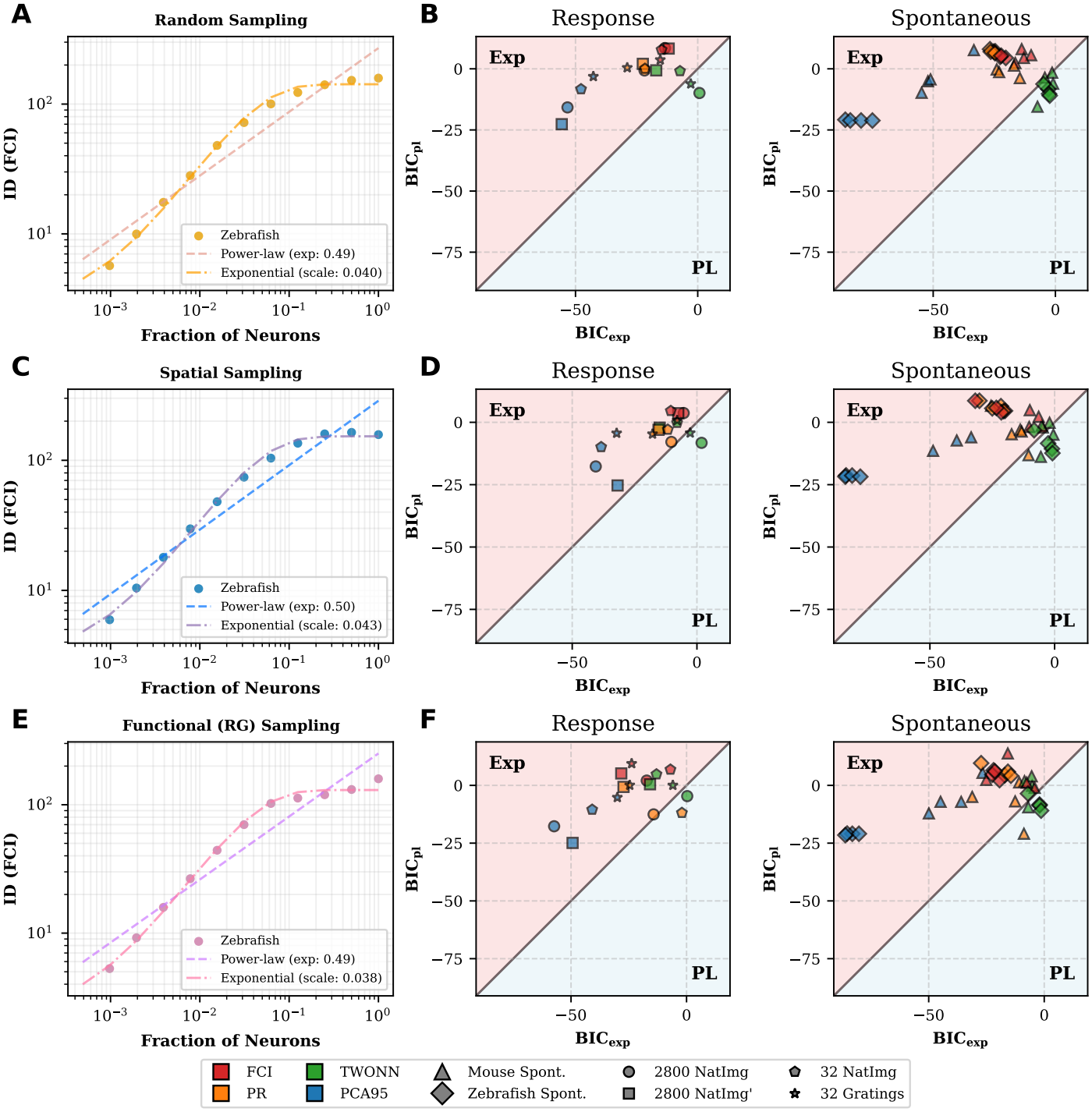
The ID saturates at ∼ 10^3^ neurons (*f ≈* 0.1) irrespective of the sampling strategy; an exponential model is preferred over a power law for all estimators except Two-NN. **(A, C, E)** Example of scaling of ID (FCI) with the fraction of sampled neurons for random (A), spatial (C) and functional (E; RG) sampling from an individual recording of the spontaneous activity in zebrafish. The dashed line is the fitted power law, the dash-and-dot line the fitted exponential. **(B, D, F)** BIC values of the exponential and power-law fits for all recordings, for response and spontaneous activity (random, spatial and functional sampling, respectively). Points in the “Exp” region indicate that the exponential model (BIC_exp_ *<* BIC_pl_) is preferred. Two-NN is the only estimator that shows power-law scaling.

The chosen sampling method affects the results only mildly. In Fig. 3C,E we present examples of scaling based on spatial and functional sampling (based on the same spontaneous zebrafish recording as in Fig. 3A). Qualitatively, the scaling is similar to that obtained with a random sampling. Fig. 3D,F show that in almost all cases, an exponential fit is preferred over a power-law one. Using *ID_PR_*, ref. [34] reported different values of estimated ID for a given fraction *f* depending on the sampling method chosen, with a definite ranking: random ID *>* spatial (geometric in ref [34]) ID *>* functional ID. In Fig. S8, we show that this ranking is approximately respected for other ID estimators, but differences in the ID values are small.

In summary, regardless of how neurons are sampled, randomly or following spatial or functional proximity, the estimated ID rapidly grows with the number of sampled neurons, saturating when a fraction *f ≈* 0.1 of neurons (∼ 10^3^ for our datasets) is taken into account.

### ID scaling with the recording length

The number of samples collected, i.e., the total length of the recording, could also affect the estimated ID. In our data, each recording includes a total of *P* samples, corresponding to consecutive time points in spontaneous recordings, and non-consecutive activity snapshots in response to different stimuli for recordings collected under visual stimulation. To probe the estimated ID’s dependence on *P*, we again employed subsampling. We considered two subsampling criteria: *random*, i.e. keeping only *m* randomly chosen samples out of *P* total samples, and *sequential*, i.e. keeping only *m* temporally contiguous samples (Methods). For spontaneous data, we expect sequential subsampling to yield lower ID estimates than random subsampling. Indeed, because of (temporal) autocorrelation, temporally contiguous samples cannot explore the whole manifold, while random samples can yield a more exhaustive exploration. For visual stimulation data, temporal correlation should have a lower impact, as activity is mostly driven by (temporally uncorrelated) external stimuli, and any temporal correlation could only be explained by the residual presence of slow, stimulation-independent neural processes. In terms of ID estimators, we expect FCI to be the most robust to subsampling, followed by PR; Two-NN is expected to be fragile.

In Fig. 4(A-D) we show two examples of ID scaling as a function of *m* for the mouse V1 data under stimulation with 2800 images and 32 gratings, using both random and sequential subsampling. While PCA-95 always exhibits a power-law growth, all other estimators tend to converge. We heuristically determined a convergence size as the number of samples at which the fitted curve is within ±5% of its asymptote *ID_∞_* (Methods). In Fig. 4E, we show the convergence size for different datasets, estimators, and sampling methods. For random sampling, FCI converges much faster than all other methods (*m <* 100; *p <* 0.001 for all estimators). See Table 1 for a comparison between methods. PR and Two-NN converge similarly (*p* = 0.353); we remark that Two-NN is fragile in high dimension. PCA requires extremely long recordings with a number of samples *m >* 10,000 similar to the number of neurons recorded. For sequential sampling, FCI exhibits a mixed behavior, with the number of samples to convergence strongly depending on the activity properties. The behavior of PR, Two-NN and PCA is similar to the one for the random sampling. In sequential sampling, only PCA differs significantly from the other estimators (Table 1).

**Figure 4:**
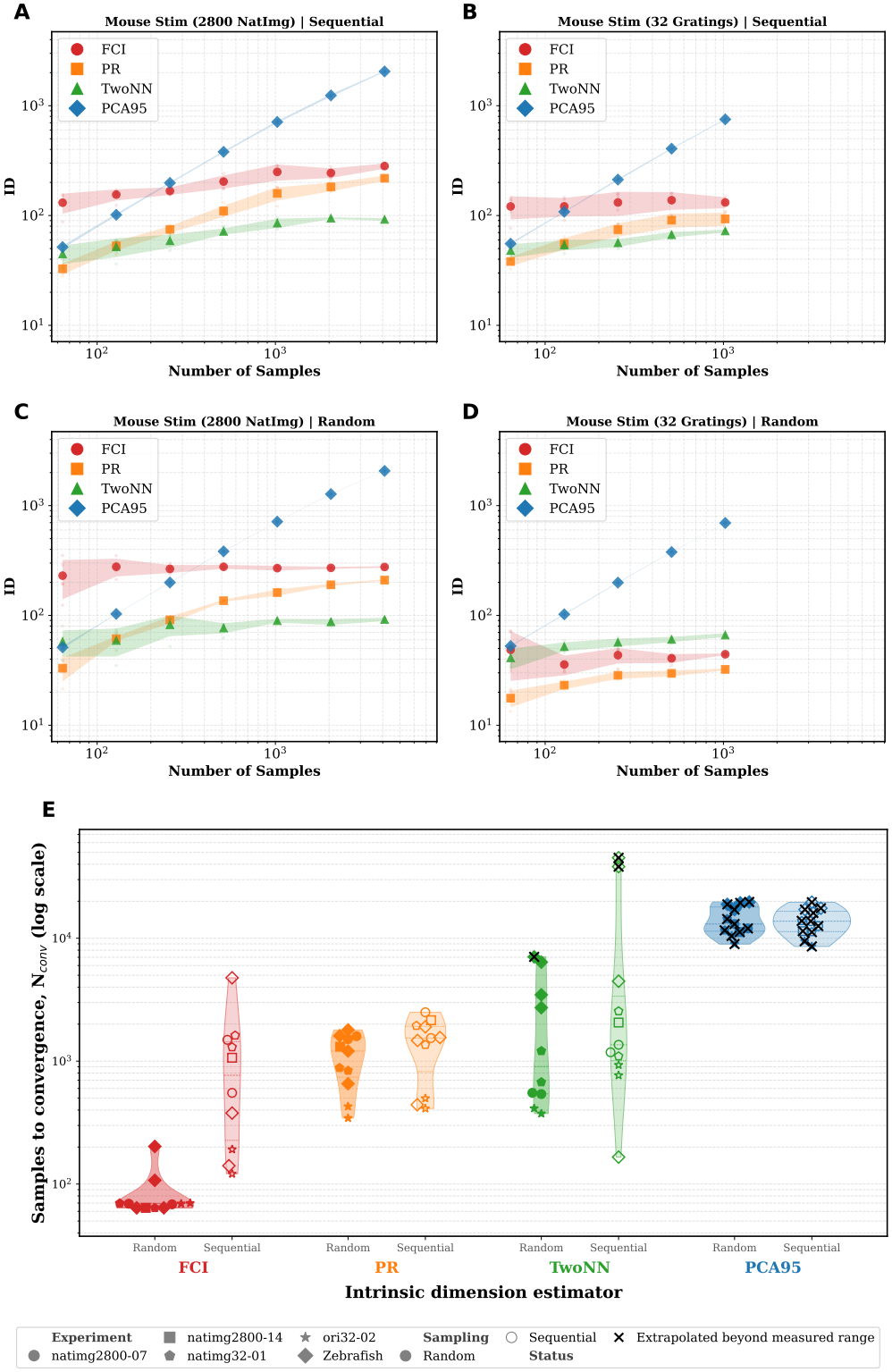
Under random sampling FCI converges with ∼ 100 samples, PR needs ≳ 10^3^ and PCA-95 over 10^4^; under sequential sampling the convergence of FCI depends on the temporal structure of the activity. **(A, B)** Sequential and **(C, D)** random subsampling for two example recordings. In sequential sampling, new samples are temporally correlated with the previous ones, so the ID depends on the portion of activity space spanned in the selected interval. Random sampling only reduces point density and not the extent of the space spanned, so FCI gives a stable ID even with few samples. **(E)** Number of samples needed for convergence (fitted ID within ±5% of *ID*_∞_). PR’s convergence is almost independent of the sampling method, Two-NN is unstable in high dimension, and PCA-95 requires a very large number of samples.

**Table 1:** Pairwise comparisons between estimators (paired *t*-tests, *n* = 12), reported separately for each sampling method. *p*-values are adjusted with the Holm method, applied within each sampling method. Cohen’s *d* is the standardized effect size of the difference. Significance: * *p <* 0.05, ** *p <* 0.01, *** *p <* 0.001, n.s. = not significant.

| Estimator pair | *p* (Holm) | Cohen's *d* | Significance |
|---|---|---|---|
| *Random sampling* |  |  |  |
| FCI vs PR | 2.23 × 10<sup>−7</sup> | −4.31 | *** |
| FCI vs Two-NN | 5.38 × 10<sup>−5</sup> | −2.60 | *** |
| FCI vs PCA-95 | 6.47 × 10<sup>−13</sup> | −16.39 | *** |
| PR vs Two-NN | 0.353 | −0.31 | n.s. |
| PR vs PCA-95 | 1.51 × 10<sup>−8</sup> | −5.82 | *** |
| Two-NN vs PCA-95 | 5.38 × 10<sup>−5</sup> | −2.60 | *** |
| *Sequential sampling* |  |  |  |
| FCI vs PR | 0.309 | −0.49 | n.s. |
| FCI vs Two-NN | 0.198 | −0.66 | n.s. |
| FCI vs PCA-95 | 6.12 × 10<sup>−5</sup> | −2.72 | *** |
| PR vs Two-NN | 0.309 | −0.36 | n.s. |
| PR vs PCA-95 | 1.29 × 10<sup>−6</sup> | −3.74 | *** |
| Two-NN vs PCA-95 | 0.014 | −1.15 | * |

## Discussion

In this work, we proposed a systematic approach to dimensionality analysis in neural recordings. Our strategy is based on the comparison of linear and non-linear estimators as a function of the fraction of sampled units. We first tested this approach on synthetic data sets with low- and high-dimension and different degrees of non-linearity, showing that non-linear methods, and in particular the lFCI, are more reliable than linear ones for curved manifolds. Importantly, the lFCI correctly detects the curvature of the manifold. We then analyzed large-scale recordings of spontaneous and stimulus-evoked brain activity from mice and zebrafish and showed that (i) neural manifolds are high-dimensional, with typical values in the range [50, 350], (ii) neural manifolds are approximately flat, and (iii) for limited temporal sampling non-linear estimators, and specifically FCI, should be preferred. In the following, we discuss these main conclusions in turn.

### Manifolds are high-dimensional

A major open question is whether the manifolds are low- or high-dimensional. Low-dimensional nonlinear manifolds may appear high-dimensional when analyzed with linear methods, so questions about dimensionality are inextricably tangled with questions about the manifold linearity or non-linearity. Our simulations (Fig. 1) demonstrated that a low-dimensional, strongly curved manifold can be clearly discriminated from a high-dimensional one. In the presence of a low-dimensional, non-linear manifold, Two-NN and lFCI correctly indicate a low ID, with lFCI additionally spotting the manifold’s nonlinearity. Linear methods (PR and PCA-95) instead may overestimate ID already for relatively weak non-linearity. In the case of a high-dimensional, linear manifold, the robust linear (PR) and nonlinear (FCI, lFCI) estimators yield quite consistent estimates, and lFCI correctly recognizes the manifold’s flatness. In particular, if the covariance matrix spectrum follows a power-law decay (the typical situation encountered in large-scale neuronal recordings), a qualitative agreement between the main estimators was obtained, suggesting that the analysis is reasonably robust with respect to the choice of estimator. Importantly, in almost all recordings, we detected relatively high dimensions ≳ 50. Moreover, the relative agreement of the estimators, together with the lack of curvature detection by lFCI, indicates that the manifolds are (approximately) flat. This result is in stark contrast with Ref. [33], which reported high curvature and a relatively low dimension. In fact, their conclusions appear to rest mainly on the discrepancy between PR and Two-NN, which was interpreted as evidence for manifold curvature. As our simulations clearly showed, Two-NN can systematically and drastically underestimate true dimensions when these are large, yielding values that are much lower than those of PR even in the absence of curvature. Due to the manifolds’ approximate flatness, nonlinear approaches are not expected to provide significant additional insight into the geometry beyond linear ones (although they are more robust to temporal undersampling, see below) – which *a posteriori* supports previous work based on linear estimators [23, 28, 31, 32, 34, 53].

### Bounded scaling of the dimension with the number of recorded units

Most experimental recordings of brain activity are severely limited in the number of units that can be recorded. Sparse electrophysiological recordings are still the norm, and even the availability of calcium imaging or advanced probes such as Neuropixels generally allows focusing only on a restricted portion of the cortex. It is then natural to ask whether one could reconstruct the neural manifold from localized or sparse recordings, and possibly provide a lower bound on the number of units that have to be recorded to obtain a relatively accurate reconstruction (in fact, the frequently reported low dimensionality could be a mere consequence of severe undersampling, rather than reflecting the true geometry of neuronal activity). Here, we systematically addressed this question by artificially subsampling our (dense) data to generate artificial sparse sampling scenarios. We employed different subsampling strategies [34]: random, spatial (selecting units that are near in real space), and functional (selecting units that are near in activity space). Spatial subsampling mimics the experimental situation where one can only record locally; functional sampling, the situation where one focuses attention on units within the same network, or with similar tuning properties [64]; random subsampling, the common experimental situation of sparse recordings. The key findings are quite invariant with respect to the specific sampling strategy used. FCI and PR scaled similarly, displaying a saturation of the dimension with the number of recorded units in log-log space. Two-NN does not show a clear saturation; however, this is more likely a reflection of Two-NN’s severe underestimation bias in high dimension, rather than evidence of an unbounded growth. A model comparison (saturating exponential vs non-saturating power-law) provided strong evidence in favor of a saturation, as the exponential model was preferred for PR and FCI. Manley et al. [32] argued that the dimension grows unboundedly with the number of recorded units. This conclusion may reflect the choice to use an estimator that, like PCA-95, is sensitive to the tail of the distribution of eigenvalues. A measure of the effective linear ID (PR, which discards the tail of the eigenvalues’ distribution) and a nonlinear measure (FCI) are concordant, both showing a clear bound. Notably, Wang et al. [34] obtained a good model of the linear structure of the data (in terms of the covariance matrix) using random matrix theory. In their model, they obtained an analytical bound on the effective linear dimension (PR) as more neurons are included in the analysis. Our findings corroborate their analysis, as the presence of a bound is confirmed by a nonlinear estimator (FCI).

Surprisingly, despite the dissimilarity between the data sets analyzed, saturation generally occurred with *N ∼* 10^3^ recorded neurons, suggesting that this number of units is sufficient for a rough characterization of the manifolds. We obviously do not expect this figure to have any type of universal validity, but we think it may provide a rough benchmark for future investigations of large-scale neural population activity in zebrafish and mouse. In fact, based on our findings we argue that a further up-scaling of the number of recorded units, reaching gargantuan numbers such as 10^6^ or more, would probably not radically alter the picture of neural population activity one can obtain with cheaper recordings.

The scaling of ID with the number of units was essentially independent of the specific sampling strategy chosen, i.e., which units were included in the analysis. This suggests that, insofar as one wishes to reconstruct the neural manifold underlying the recordings, the main limitation is the number of units one can record, as results can be weakly sensitive to the specific placement of electrodes or the field of view in calcium imaging. In fact, we suspect that this property holds because we focused either on whole-brain, spontaneous activity (which is rather diffuse and possibly dominated by delocalized global modes), or on V1, where units that are functionally clustered (having, e.g., a similar receptive field) do not form spatially separate clusters.

### Scaling of the dimension with recording length

While seldom discussed, practical limitations on the duration of the recording sessions or the width of the stimulus set can largely affect multivariate statistics [65], and hence the reconstruction of the neural manifold [30]. Again, we used an artificial subsampling procedure to analyze the scaling of the ID with the number of independent population activity configurations recorded (corresponding to the recording duration for spontaneous activity, and the number of recorded responses for stimulation-evoked activity). Contrary to the other cases, here the choice of estimator becomes crucial. The FCI estimator allows for a correct ID reconstruction even with a number of configurations that is comparable or lower than the estimated dimension. This is not surprising, as the manifolds are approximately flat, and in this condition the estimator is known to be robust to undersampling [51, 52]. All other estimators converge at a much larger number of configurations (at least 10^3^ for PR).

### Limitations

Our analysis focused entirely on calcium imaging recordings. Future work should replicate the analysis using electrophysiological recordings, or other imaging modalities (e.g., functional magnetic resonance imaging in humans). We did not try to account for “noisy” vs. “non-noisy” activity. Although several authors have proposed procedures to remove “neural noise”, they are generally based on labeling as noise all activity dimensions that are not shared (among separate populations, or successive recordings). We doubt that making this signal-noise distinction would significantly alter the main conclusions reached here. Yet, this could affect dimensionality estimates and deserves to be explored in depth in future work. Our analysis was restricted to linear and nonlinear ID estimators, and we did not consider all possible approaches to dimensionality reduction and estimation. For example, we did not include autoencoders, which are increasingly used in this setting [27, 38]. Based on our findings, we believe that using nonlinear dimensionality compression would not offer much more than linear compression (PCA-based); this could be explicitly tested in future work.

## Code and Data Availability

Code and data will be available upon reasonable request

## Acknowledgments

JF, RP, AZ, MDM and MA acknowledge support from the Italian Ministry of University and Research, through the PRIN grant 2022HSKLK9, “Unveiling the role of low dimensional activity manifolds in biological and artificial neural networks”, CUP C53D23000740006. JF acknowledges support from the Italian Ministry of University, National Recovery and Resilience Plan (NRRP), through project MNESYS (PE0000006) – A Multiscale integrated approach to the study of the nervous system in health and disease (DN. 1553 11.10.2022). FL acknowledges support from the European Union’s Horizon research and innovation program under the Marie Sklodowska-Curie Grant Agreement No. 101066790. FL and IT acknowledge support from the program TAlent in ReSearch@University of Padua – STARS@UNIPD (project BRAINCIP—Brain criticality and information processing)

## Supplementary Figures

**Figure S1:**
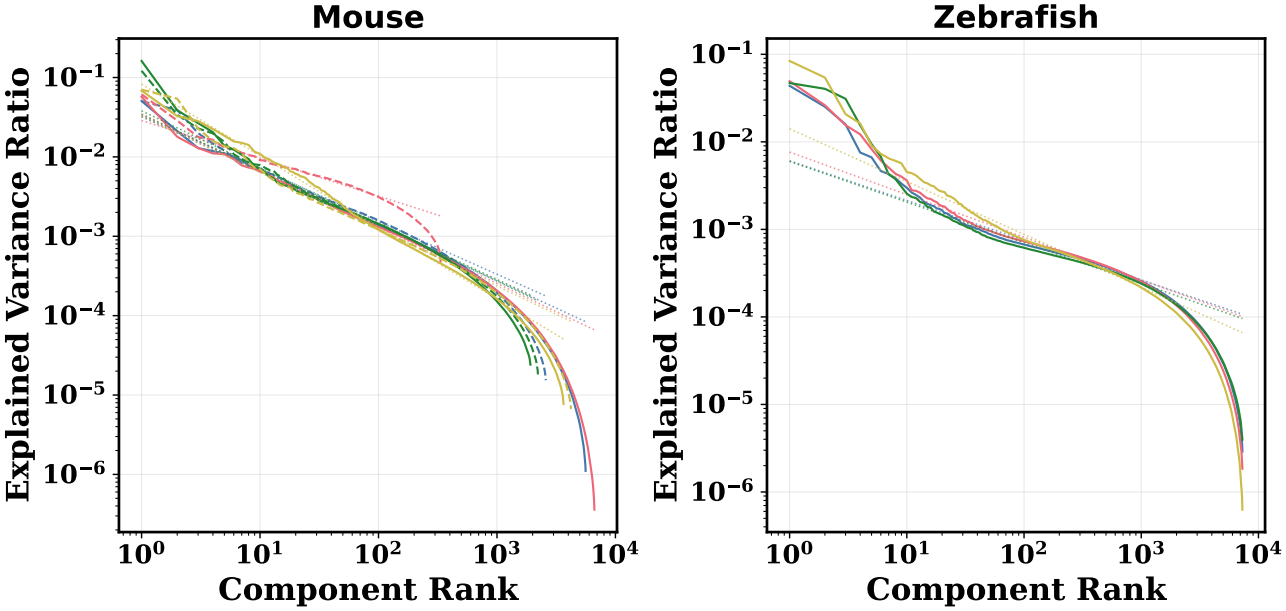
Covariance spectra follow a power law with exponent ≈ 1 over about three decades in both mouse and zebrafish, followed by a sharp drop at high ranks. Eigenvalue spectra (explained variance ratio versus component rank, log-log scale) for the mouse (left) and zebrafish (right) recordings; the dotted gray lines are power-law reference lines.

**Figure S2:**
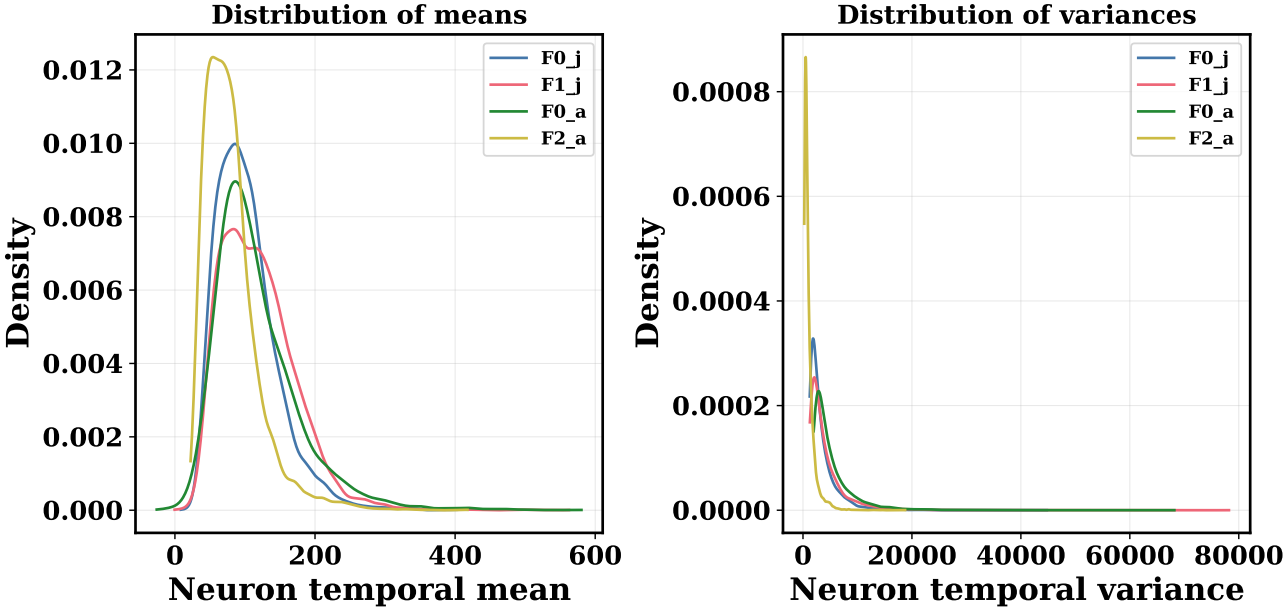
The four zebrafish show different distributions of the mean and variance of neuronal activity. For zebrafish recordings (*n* = 4), we computed the mean and the variance of each neuron’s activity trace.

**Figure S3:**
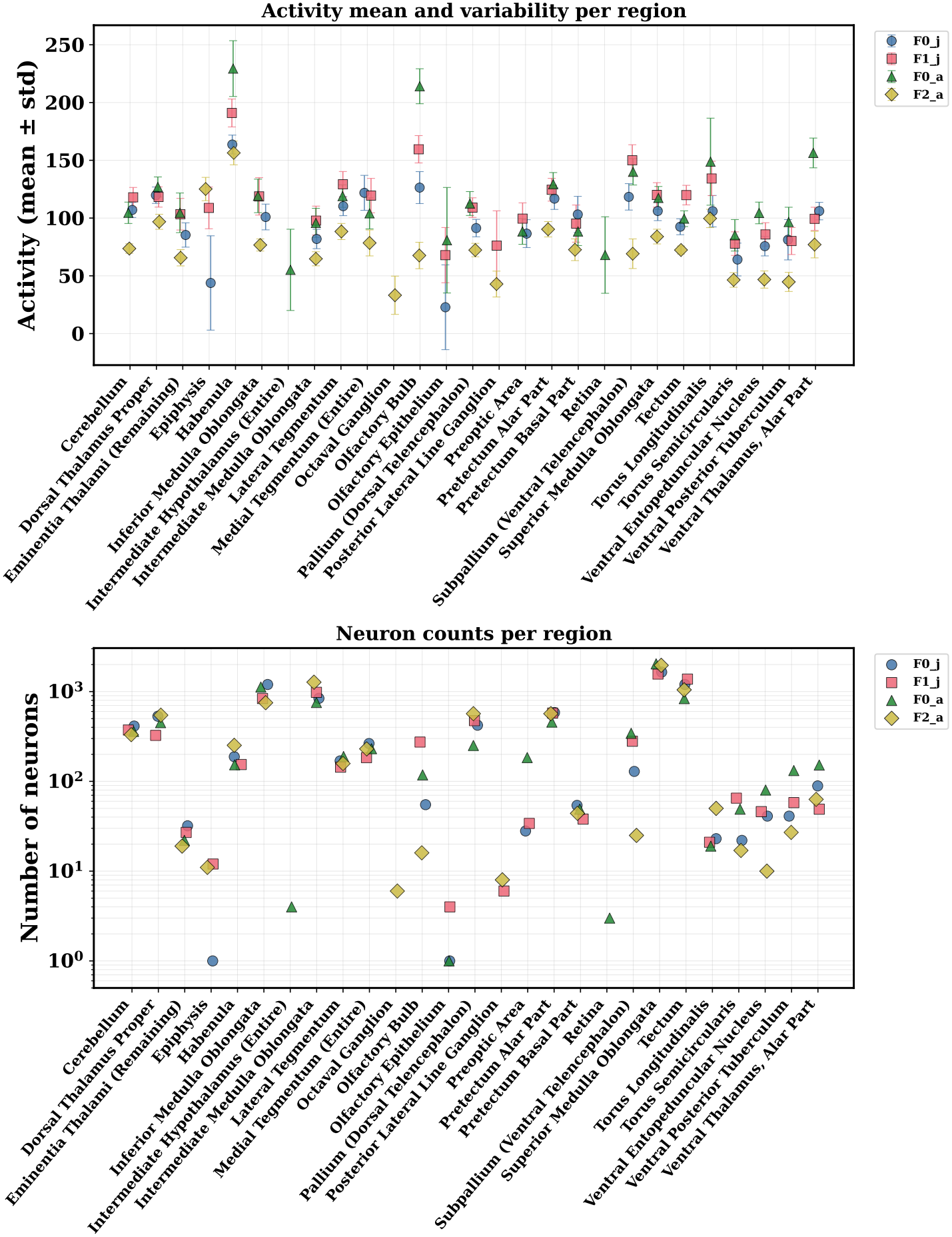
The four zebrafish differ in the number of recorded neurons and in the activity of each brain region, reflecting the differences in ID results. Top: average activity for each region; bottom: number of neurons belonging to each region.

**Figure S4:**
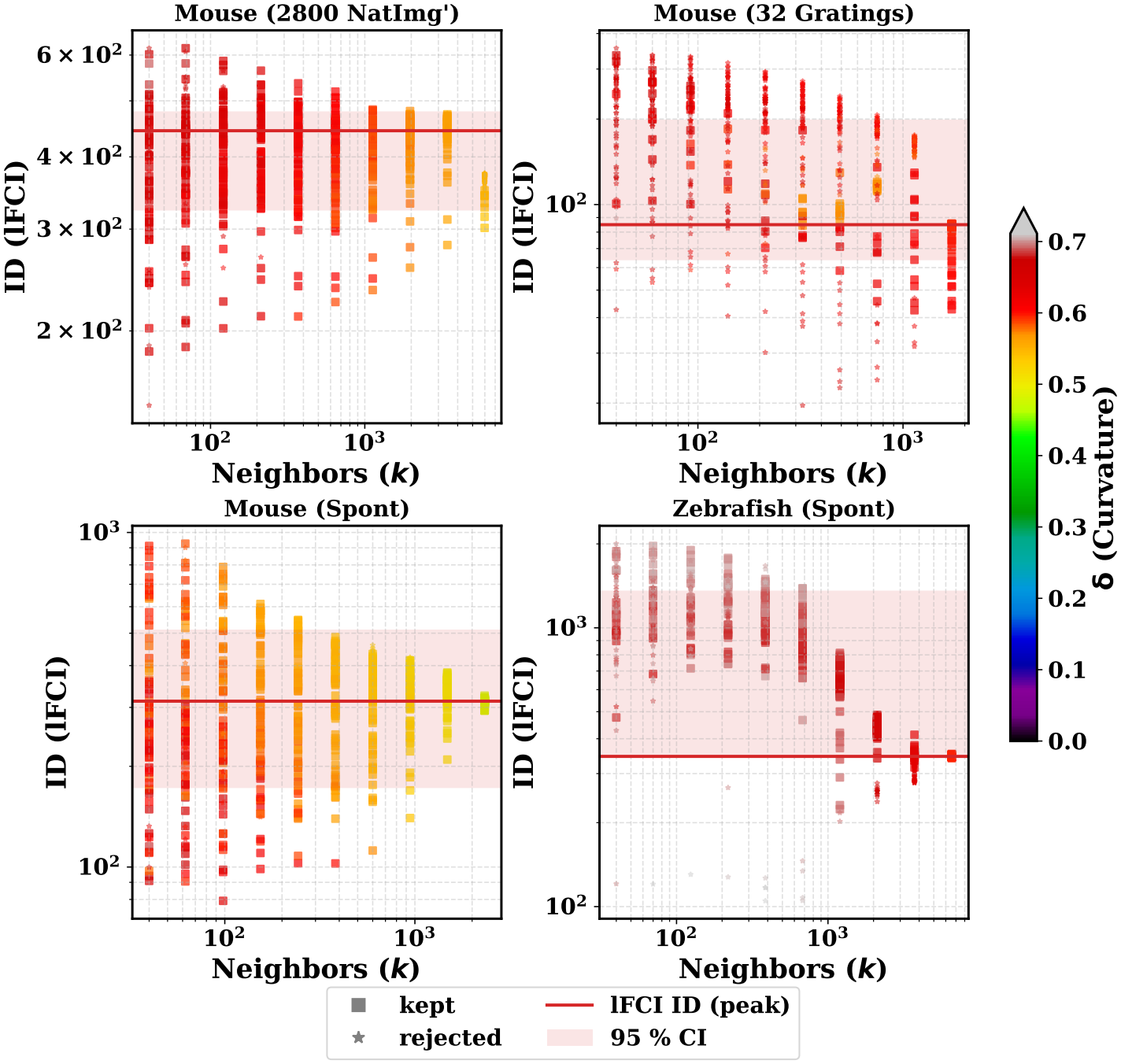
lFCI local ID estimates decrease and stabilize with neighborhood size, and curvature remains low (*δ <* 1) in all recordings. lFCI analysis: ID distribution as a function of the neighborhood size. This behavior is a symptom of a flat manifold with strongly unequal variance along its axes.

**Figure S5:**
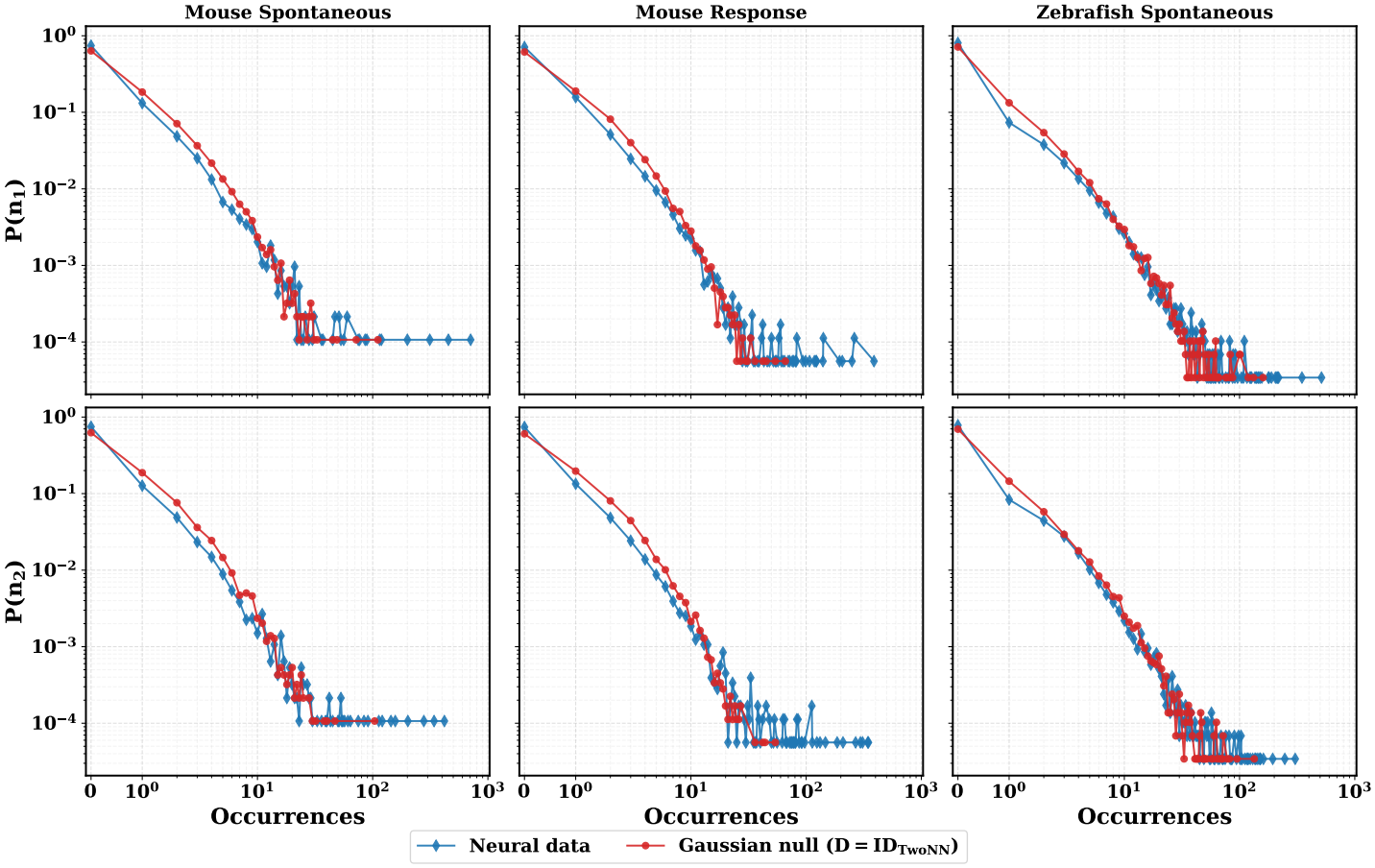
Two-NN underestimation of the ID is associated with an excess of “super-neighbors” (points representing low population activity) in the mouse recordings. In several recordings, there are points corresponding to low population activity. In high dimension, these points tend to act as “super-neighbors”, i.e., they are first or second neighbors for a large number of points, and can systematically bias the Two-NN statistics, leading to underestimation of the ID. For each point (population activity vector) in each dataset, we computed the number of points for which it is a first neighbor (*n*_1_) and the number of points for which it is a second neighbor (*n*_2_). Here, we show the empirical distribution function of *n*_1_ and *n*_2_, together with the same empirical distribution for a “null model” corresponding to points sampled from a Gaussian distribution in a dimension equal to *ID_TwoNN_* and with uniform variance. In cases where Two-NN underestimated the ID compared to FCI (mouse V1 recordings with 2,800 images; mouse V1 spontaneous recordings), the number of these super-neighbors was much larger than expected in a regular (Gaussian) distribution. In cases where Two-NN estimated an ID similar to that of FCI (zebrafish spontaneous recordings), this feature was much less pronounced.

**Figure S6:**
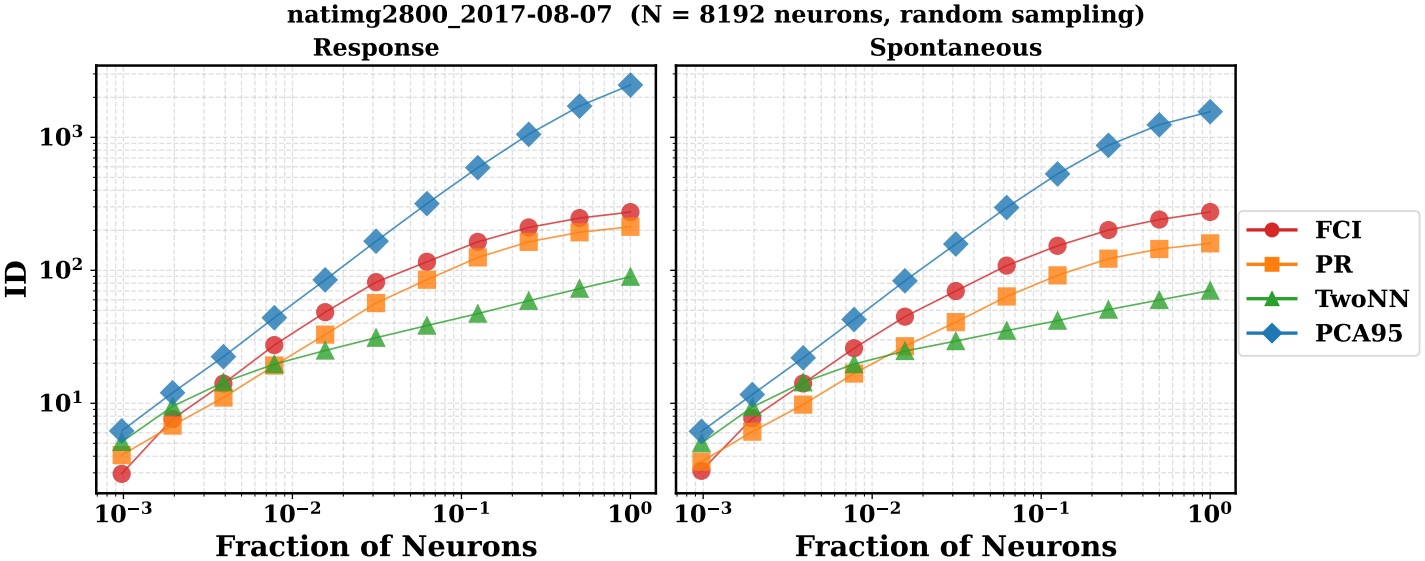
Two-NN grows as a power law and underestimates the ID, PCA-95 overestimates it, and FCI and PR agree and slow down with the number of neurons. Scaling of the ID as a function of the fraction of sampled neurons (2,800 natural images, *N* = 8,192, random sampling), for response (left) and spontaneous (right) activity.

**Figure S7:**
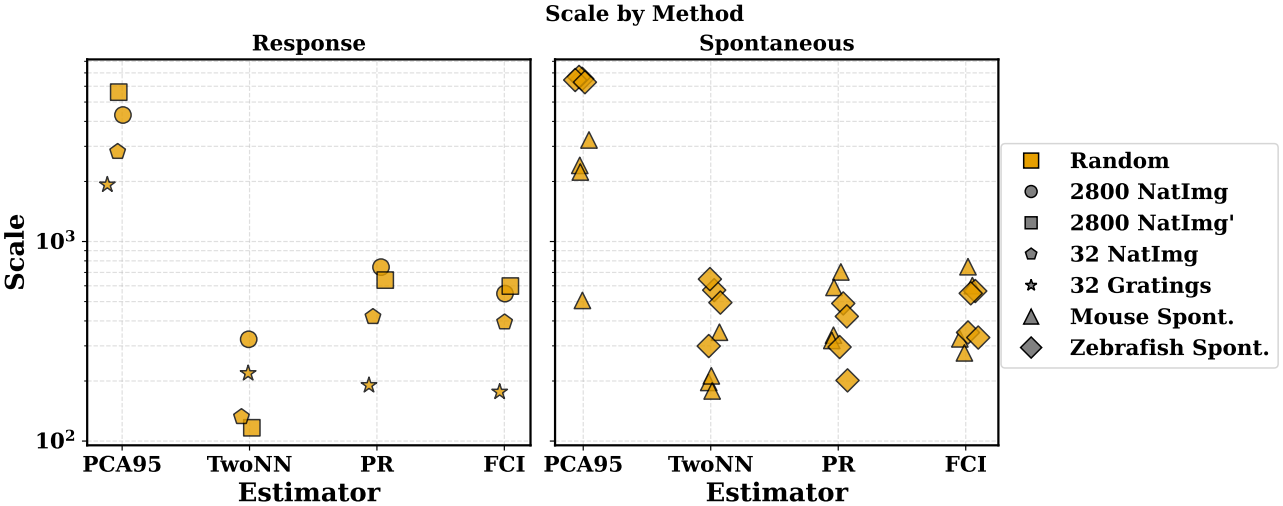
PCA-95 needs more neurons than other estimators to reach a stable ID; for PR and FCI the scale grows with stimulus complexity. The scale is the size 1*/c* of the exponential fit of the ID estimate for each method, shown for response (left) and spontaneous (right) activity.

**Figure S8:**
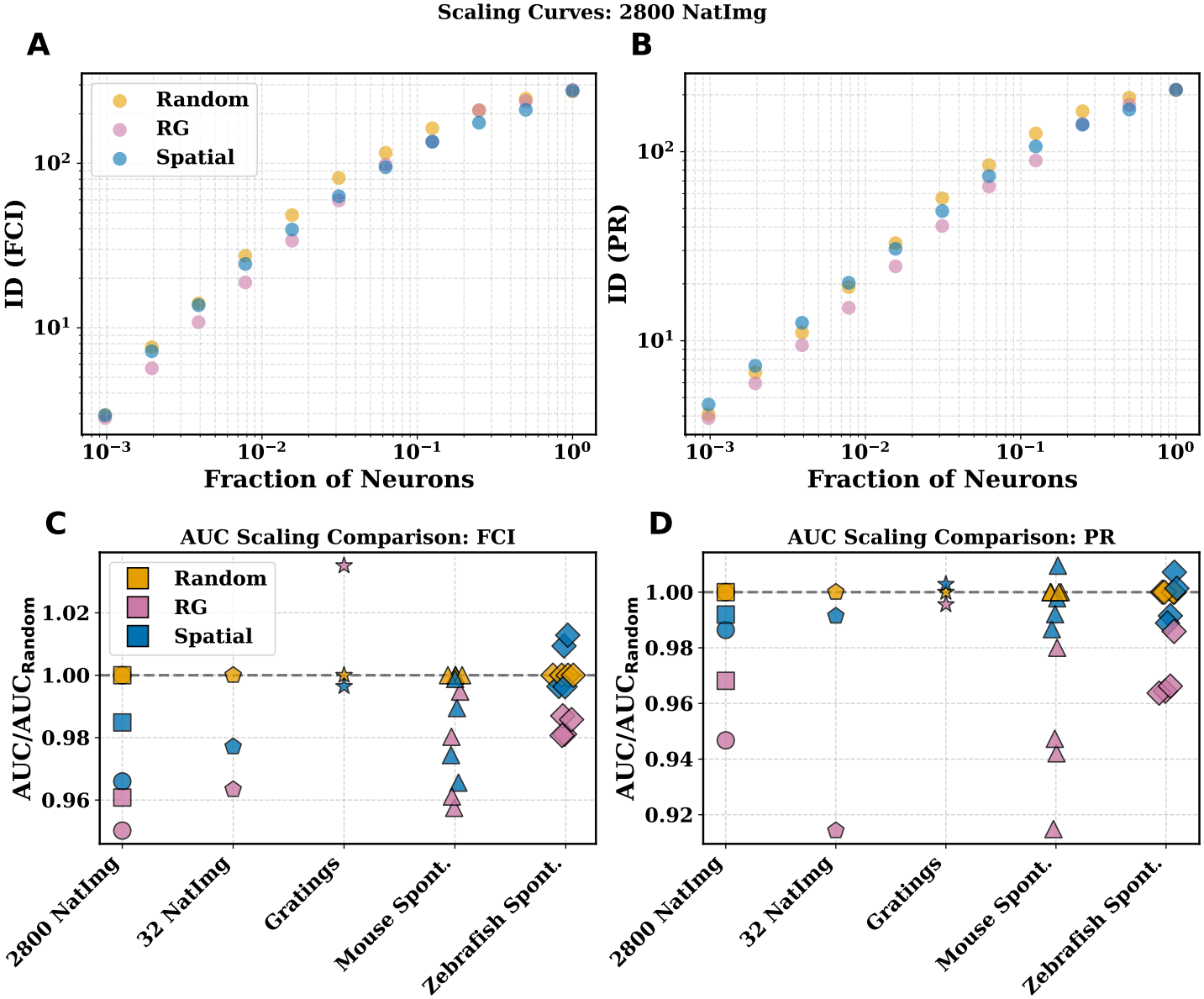
The sampling strategy has only a small effect on ID scaling, and the expected ranking random *>* spatial *>* functional is approximately respected. Using PR, Ref. [34] reported different values of the estimated ID for a given fraction *f* depending on the sampling method chosen, with a definite ranking: random ID *>* geometric ID *>* functional ID. This would imply a corresponding ordering of the curves *ID*(*f*) obtained with different sampling methods. In **(A-B)** we show the three curves for a specific data set (natimg2800) and two ID estimation methods (FCI and PR): the ordering is respected, even though the different curves are very close to each other. To investigate the ordering systematically, we computed the area-under-the-curve (AUC) for the *ID*(*f*) curves. If the ordering is respected, one would expect AUC(random) *>* AUC(spatial) *>* AUC(functional). In **(C-D)**, we show the AUC values for all datasets, sampling methods, and for both FCI and PR, normalized by AUC(random). The expected ranking, AUC(random) *>* AUC(spatial) *>* AUC(functional), is found in 8 out of 12 cases for both FCI and PR, but all AUC values are in the range [0.91, 1.04], implying that differences between the curves are small.

